# Oral Microbiome Classification of Elevated Blood Pressure in Adolescents

**DOI:** 10.64898/2026.12.18.775401

**Authors:** Dalal Alowaisheer, Shahad Bujarrah, Shaima Abutaleb, Nora Alowaisheer, Shooq Alkandari, Maryam Alrashed, Haneen Alonaizi, Aayah Alkandari, Rasheeba Iqbal, Mohammad Malik, Shihab Kochumon, Hend Alqaderi

## Abstract

**Background:** The human microbiome is associated with metabolic syndrome, of which elevated blood pressure is a key component. Although the relationship between the gut microbiome and hypertension has been extensively studied, the role of the oral microbiome remains less explored. Oral microbiome sampling offers a minimally invasive approach for research and testing. This study evaluates the ability of oral microbiome profiles to classify blood pressure status in adolescents.

**Methods:** In a cross-sectional cohort of 150 adolescents aged 11–21 years (median age 16 years), oral microbiome profiles (417 species) and 323 blood metabolites were analyzed. Three regularized random-forest classifiers, oral microbiome, blood metabolites, and combined, each including age, sex, body mass index and diabetes status as covariates, were evaluated by stratified five-fold cross-validation with all preprocessing performed inside training folds. Performance was estimated from pooled out-of-fold predictions in metabolomics-eligible participants. Alpha and beta diversity were assessed in all 150 participants.

**Results:** The oral microbiome classifier had the highest observed area under the curve (AUC 0.696, 95% CI 0.586–0.784), compared with 0.629 (95% CI 0.522–0.729) for the blood-metabolite comparator; combining both modalities did not improve discrimination (0.674, 0.564–0.768). Shannon diversity did not differ between groups (p = 0.092), whereas Bray–Curtis community composition did, with a small effect (PERMANOVA R^2^ = 0.036, p = 0.001). Porphyromonas catoniae ranked highest among microbial features.

**Conclusions:** Saliva-derived microbial profiles classified blood pressure status above chance in adolescents and had a higher observed AUC than blood metabolites in this cohort.

## Introduction

Hypertension is among the most prevalent chronic conditions worldwide and a principal driver of cardiovascular, cerebrovascular and renal disease. Although it has traditionally been framed as an adult-onset condition, elevated blood pressure is increasingly recognized in children and adolescents, with a global pediatric prevalence of approximately 4% [1]. Early identification matters because childhood blood pressure tracks into adulthood: children in the upper part of the blood pressure distribution are substantially more likely to become hypertensive adults [2], and current pediatric guidelines therefore emphasize routine screening and early risk-factor modification [3]. Risk is concentrated further in adolescents with diabetes, among whom elevated blood pressure is both more common and more likely to progress than in the general pediatric population [4,5].

A systematic review of 17 studies and more than 6,000 participants confirmed reproducible oral microbiome compositional differences between hypertensive and normotensive individuals, while noting substantial inconsistency in which specific taxa are implicated [13]. Additionaly, a decade-long cohort of more than 1,200 postmenopausal women showed that baseline subgingival composition predicted incident hypertension, indicating that oral dysbiosis may precede rather than merely follow elevated blood pressure [14]. Furthermore, cross-sectional study of elderly Chinese adults identified further hypertension-associated genera, including *Treponema* and *Leptothrix*, and used random-forest modeling to classify hypertensive status from oral microbial features [15]. More recently, a nationally representative analysis reported independent associations between several oral genera and hypertension, together with an inverse association for phylogenetic diversity, while also showing that dietary pattern modifies these relationships [16].

Three gaps constrain this literature. First, it is drawn almost exclusively from adult and elderly cohorts. Adolescents differ from these populations in blood pressure regulation, hormonal status, adiposity distribution and oral microbiome maturity, and no prior study has examined the oral microbiome–blood pressure relationship in an adolescent sample. Second, most studies test taxa one at a time, which discards the coordinated, multivariable structure of microbial communities; supervised machine learning is better suited to this structure, provided that preprocessing and feature selection are confined to training data to avoid optimistically biased performance [17]. Third, the oral microbiome has rarely been benchmarked against an alternative molecular modality measured in the same participants, so it is unclear whether a salivary signal adds anything beyond what circulating biomarkers already capture.

We therefore evaluated whether oral microbial composition can classify blood pressure status in a cross-sectional adolescent cohort, using a random-forest framework, and compared it directly against a blood-metabolite classifier and a combined classifier fitted in the same participants. We hypothesized that adolescents with elevated blood pressure would show a distinct salivary community, sufficient to classify blood pressure status above chance.

## 2. Materials and Methods

### 2.1. Study population

Ethical approval for this study was granted by the Kuwait Ministry of Health, Tufts University and the Dasman Diabetes Institute. A total of 150 participants aged 10–21 years were enrolled, comprising 103 individuals with type 1 diabetes (T1D) and 47 controls without T1D. The study team included a coordinator, licensed dentists and a phlebotomist. Recruitment took place through diabetes clinics, hospitals and public schools across Kuwait. Eligibility criteria were being between 10 and 21 years of age, of any sex or nationality, and providing informed consent or assent. Individuals with other autoimmune conditions or cancer were excluded. Potential participants were approached directly, provided with a detailed explanation of the study and enrolled once consent was obtained. Following enrollment, appointments were scheduled with appropriately age-matched controls. A subset of these participants with paired saliva and plaque samples was analyzed in a previous report comparing salivary and plaque microbiomes [18]; the present study uses all participants with saliva sequencing, adds plasma metabolomics, and applies different analytic methods.

### 2.2. Clinical and anthropometric examinations

Blood pressure was measured at a single study visit using a mercury sphygmomanometer. The binary outcome was defined as high blood pressure when systolic blood pressure (SBP) was at least 130 mmHg or diastolic blood pressure (DBP) at least 80 mmHg, and normal blood pressure otherwise. Because all but nine participants were aged 13 years or older, this absolute threshold corresponds directly to the Stage 1 hypertension criterion of the 2017 American Academy of Pediatrics Clinical Practice Guideline for Screening and Management of High

Blood Pressure in Children and Adolescents [3]. For the nine participants under 13 years, that guideline instead defines hypertension by age-, sex- and height-specific percentiles (SBP or DBP at or above the 95th percentile); when the outcome was recomputed using these percentiles, the guideline-based classification agreed with the absolute-threshold label in all 149 participants for whom height was recorded, and the absolute-threshold label was therefore retained. Throughout this paper, the term high blood pressure denotes this single-visit outcome category rather than a clinical diagnosis of hypertension, which requires elevated readings at three separate visits [3].

Waist circumference was measured with a disposable paper tape at the midpoint between the lowest rib and the iliac crest, recorded to the nearest 0.1 cm during minimal respiration. Height and weight were measured with a calibrated scale, with height recorded in centimeters and weight in kilograms, and body mass index (BMI) was calculated as weight (kg) divided by height squared (m^2^). All measuring instruments were calibrated.

A comprehensive periodontal evaluation was conducted on the Ramfjord index teeth [19], proceeding systematically from sextant 1 through 6. Probing depths were recorded at six sites per tooth (mesiobuccal, midbuccal, distobuccal, mesiolingual, midlingual and distolingual) using a UNC-15 mm periodontal probe. Additional clinical parameters, including bleeding on probing and the presence of plaque or calculus, were documented electronically. Dental caries was assessed using a mouth mirror and explorer under standardized lighting conditions. The number of decayed, missing and filled teeth (DMFT) was recorded according to World Health Organization criteria [20]. To minimize variability and ensure consistency, all examining dentists underwent calibration prior to data collection. Periodontal disease was defined as a probing depth of at least 4 mm on the Ramfjord index teeth [18], and DMFT was calculated as the sum of decayed, missing and filled teeth.

### 2.3. Sample collection and preparation

#### Saliva

Saliva samples were collected using pre-labeled sterile 15 mL tubes. Participants first rinsed with water, swallowed, and then provided unstimulated saliva by passive drooling until approximately 4 mL was obtained. Tubes were immediately sealed, wiped with alcohol for disinfection and transported on ice to the laboratory. All samples were processed on the day of collection according to a standardized protocol. Each specimen was aliquoted into four 1 mL fractions and stored at −80 °C until further analysis.

#### Blood

Venous blood samples were collected into sterile tubes containing ethylenediaminetetraacetic acid (EDTA) as an anticoagulant. To maintain analyte stability, plasma separation was initiated within 30 minutes of collection by centrifuging the samples at 1000 × g for 15 minutes at 2–8 °C. Following centrifugation, the supernatant was immediately aspirated and processed for downstream biochemical analysis. For samples not assayed immediately, aliquots were stored at −80 °C to maintain protein and metabolite integrity. Plasma metabolomics data were available for 116 of the 150 participants; the remaining 34 participants declined blood collection and provided saliva only.

#### DNA extraction and 16S rRNA gene sequencing

Microbial DNA from saliva samples was extracted using the PureLink™ Microbiome DNA Purification Kit (Thermo Fisher Scientific, USA) and quantified with a Qubit 4 fluorometer (Thermo Fisher Scientific, USA) following the manufacturer’s protocols. For each library preparation, 2.5 μL of purified DNA at a concentration of 5 ng/μL was used. The bacterial 16S rRNA V3–V4 regions were amplified with primers containing overhang adapters (forward: 5′-TCGTCGGCAGCGTCAGATGTGTATAAGAGACAGCCTACGGGNGGCWGCAG-3′; reverse: 5′-GTCTCGTGGGCTCGGAGATGTGTATAAGAGACAGGACTACHVGGGTATCTAATCC-3′). PCR amplification was performed with KAPA HiFi HotStart ReadyMix according to the manufacturer’s instructions. Amplicons (~550 bp) were verified on an Agilent Bioanalyzer using the DNA 1000 chip and purified with AMPure XP beads (Agilent, USA). Dual indexing was carried out using the Nextera XT Index Kit (Illumina, USA). Indexed libraries were normalized, multiplexed (4 nmol per sample), denatured and diluted to a final concentration of 6 pM. The pooled libraries were combined with 5% denatured PhiX control and sequenced on the Illumina MiSeq platform using the MiSeq Reagent Kit v3 (600-cycle), generating 2 × 300 bp paired-end reads.

#### Sequence Quality Control and Bioinformatics Processing

Sequence data processing was performed using QIIME 2 (Quantitative Insights Into Microbial Ecology 2, version 2020.2). Raw paired-end sequences were demultiplexed and imported into the QIIME 2 environment using a manifest file mapping sample IDs to their corresponding forward and reverse fastq absolute file paths. Quality filtering, error correction, chimera removal, and dereplication were executed using the DADA2 pipeline embedded within QIIME 2 (qiime dada2 denoise-paired). Forward and reverse reads were truncated based on interactive quality profiles to optimize merge parameters and ensure high-quality read overlap. Taxonomic assignment was performed on the representative ASV sequences using a pre-trained Naive Bayes classifier via the q2-feature-classifier plugin (classify-sklearn). Sequence reads were classified against the SILVA 138 reference database (Quast et al., 2013). Taxonomic distributions were subsequently collapsed and visualized across multiple hierarchical depths, including Phylum, Class, Order, Family, Genus, and Species levels.

### 2.6. Targeted metabolomics analysis

Plasma metabolites were analyzed using a quantitative targeted metabolomics method with the AbsoluteIDQ p400 HR kit (Biocrates Life Sciences AG, Innsbruck, Austria). This kit provides quantitative data on up to 408 metabolites spanning 11 classes, including amino acids, biogenic amines, acylcarnitines, glycerophospholipids (phosphatidylcholines and lysophosphatidylcholines), glycerides (triglycerides and diglycerides), hexoses and cholesterol esters.

Quantification combined liquid chromatography–high-resolution mass spectrometry (LC-HRMS) for amino acids and biogenic amines with flow injection analysis–HRMS (FIA-HRMS) for all other metabolites. LC-HRMS quantification used a 7-point calibration curve, while FIA-HRMS used a single-point calibrator. Quality control samples were included in each plate, comprising a zero sample, three blanks and three quality-control levels, with the medium level injected five times.

Following the manufacturer’s instructions, 10 μL of plasma was pipetted into a 96-well kit plate containing internal standards and dried for 30 minutes using a nitrogen evaporator. Samples were derivatized with 50 μL of a 5% phenyl isothiocyanate solution (water:ethanol:pyridine, 1:1:1), incubated for 20 minutes and dried under nitrogen for 60 minutes. Metabolites were extracted using 300 μL of 5 mM ammonium acetate in methanol, shaken at 450 rpm for 30 minutes at room temperature and collected in a capture plate for the FIA-HRMS run. For the LC-HRMS run, 150 μL from the capture plate was transferred and diluted with 150 μL LC-MS grade water.

Analyses were conducted on a Q-Exactive HF hybrid quadrupole-Orbitrap mass spectrometer (Thermo Scientific) equipped with an electrospray ionization source coupled to a Vanquish Duo UHPLC system, in both positive and negative ionization modes. The LC-HRMS chromatographic program used a 5.8-minute gradient at a 0.8 mL/min flow rate at 50 °C. For the FIA-HRMS run, 20 μL of sample was injected and analyzed for 3 minutes at varying flow rates. LC-HRMS data were preprocessed with XCalibur Quan 4.1 software, and data from the three runs for each sample were processed using Biocrates MetIDQ software. Metabolites failing kit-level quality control were not exported, so that the analysis workbook contained 329 metabolite-block columns of the 408 the kit can report.

### 2.7. Statistical Analysis

Descriptive and classification analyses were restricted to participants meeting a metabolomics high-completeness criterion of at least 95% observed values across the 323 metabolites. This yielded 114 participants: 56 with high blood pressure and 58 with normal blood pressure. Oral microbiome diversity and genus-composition analyses used all 150 participants (65 high blood pressure, 85 normal blood pressure). The oral microbiome species table contained 417 species and no missing abundance values. Three random-forest classifiers were evaluated. The primary non-invasive oral microbiome classifier included age, sex, BMI, diabetes status and the 417 oral microbiome species. The blood-metabolite comparator included age, sex, BMI, diabetes status and 323 eligible blood metabolites.

### 2.18. Descriptive characteristics

Table 1 was prepared without imputation. Continuous variables are reported as median and interquartile range (IQR) and compared using two-sided Mann–Whitney U tests. Categorical variables are reported as number and percentage among participants with observed values, and compared using Fisher’s exact test.

**Table 1.** Descriptive characteristics of the classification analysis sample.

| **Characteristic** | **High blood pressure<br>(n = 56)** | **Normal blood pressure<br>(n = 58)** | P Value |
|---|---|---|---|
| Age, years — median [IQR] | 16.0 [15.0–17.2] | 16.0 [14.2–17.0] | 0.961 |
| Female — n (%) | 30 (53.6) | 37 (63.8) | 0.342 |
| BMI, kg/m<sup>2</sup> — median [IQR] | 25.2 [21.0–29.4] | 22.6 [20.0–25.2] | 0.021 |
| Waist circumference, cm — median [IQR]<sup>a</sup> | 85.0 [75.8–100.2] | 80.5 [75.0–88.0] | 0.098 |
| Neck circumference, cm — median [IQR]<sup>a</sup> | 40.0 [37.0–42.0] | 38.0 [36.0–40.0] | 0.037 |
| Systolic BP, mmHg — median [IQR]<sup>b</sup> | 120.0 [120.0–124.2] | 115.0 [106.0–121.4] | 4.8 × 10<sup>−5</sup> |
| Diastolic BP, mmHg — median [IQR]<sup>b</sup> | 80.5 [80.0–82.5] | 70.5 [66.5–75.0] | 1.7 × 10<sup>−18</sup> |
| Type 1 diabetes — n (%) | 48 (85.7) | 39 (67.2) | 0.027 |
| DMFT — median [IQR] | 5.5 [1.8–9.0] | 6.0 [2.0–9.0] | 0.912 |
| Decayed teeth — median [IQR] | 4.0 [1.0–8.0] | 2.5 [1.0–6.0] | 0.324 |
| Periodontal disease — n (%)<sup>c</sup> | 13 (23.2) | 8 (14.3) | 0.333 |

Continuous variables are median [interquartile range] and were compared using two-sided Mann–Whitney U tests; categorical variables are n (% of participants with observed values) and were compared using Fisher's exact test. p values are nominal and uncorrected for multiple comparisons; excluding the outcome-defining SBP and DBP comparisons, no remaining comparison survives an approximate Bonferroni threshold of 0.005. DMFT, decayed, missing and filled teeth.<sup>b</sup> SBP and DBP operationally define the high/normal blood pressure grouping and are reported as descriptive outcome checks only; neither was used as a predictor. <sup>c</sup> Probing depth ≥ 4 mm on the Ramfjord index teeth.

#### Oral microbiome alpha diversity

Alpha diversity was evaluated in all 150 included participants. Species counts were converted to within-participant proportions by dividing each abundance by the participant-specific sum across all 417 species. Shannon diversity was calculated as the negative sum of p × ln(p) over species with non-zero relative abundance. Distributions were displayed as group-specific boxplots with individual participant points and compared using a two-sided Mann–Whitney U test. No metabolite-based exclusion, imputation, prevalence filtering or covariate adjustment was applied to this descriptive analysis.

#### Oral microbiome beta diversity and PERMANOVA

Between-participant community dissimilarity was quantified using Bray–Curtis distance on the complete 417-species abundance matrix for all 150 participants. Principal coordinates analysis (PCoA) was performed by double-centering the squared distance matrix and eigendecomposing the resulting Gram matrix; coordinates were calculated from positive eigenvalues, and the percentage shown for each axis was its positive eigenvalue divided by the sum of all positive eigenvalues. Participants were plotted on the first two axes with group-specific normal-theory ellipses added for visualization only.

The unadjusted association between blood pressure group and community composition was assessed using one-factor PERMANOVA with 999 label permutations [26]. Total sums of squares were calculated from all pairwise squared distances, within-group sums of squares from within-group pairwise distances, and the pseudo-F statistic from the ratio of among-group to within-group mean squares. The p value used the plus-one correction, and R^2^ was calculated as the among-group sum of squares divided by the total.

### 2.17. Genus-level composition

Species columns were assigned to genus using the first taxonomic name token after removal of accession-like placeholder codes, and species sharing a genus were summed within participant. Genus abundances were converted to participant-level relative abundance and genera ranked by mean relative abundance across all 150 participants. The 15 most abundant genera were retained individually and all remaining genera aggregated as Other, displayed as 100% stacked bars per participant and faceted by blood pressure status.

Model performance was estimated by stratified five-fold cross-validation with shuffling and a fixed random seed. The same deterministic fold generator was used separately for each of the three model specifications, preserving the high-versus-normal blood pressure outcome distribution as closely as possible in every split. Four folds used 91 participants for training and 23 for evaluation; the fifth used 92 and 22. Every preprocessing decision that could depend on feature distributions was estimated from the training partition only and then applied unchanged to the corresponding held-out partition [17].

To reduce sparsity and limit overfitting on rare taxa, unsupervised prevalence filtering was applied to classifiers containing the oral microbiome. Filtering was performed within the training partition only: a species was retained if its abundance exceeded zero in at least 5% of training participants, and the training-derived feature list was then applied unchanged to the held-out partition, so that no information from held-out samples informed feature selection. The threshold was applied without reference to outcome status. Because fold-specific training sets differ slightly, the retained feature count varied across folds. Across primary folds, the oral microbiome classifier retained 258–265 species plus four covariates, yielding 262–269 predictors. Metabolite data were not prevalence-filtered, as quantified values were available for essentially all participants; the blood-metabolite comparator therefore retained all 323 metabolites plus the same four covariates (327 predictors). The combined classifier retained 585–592 features, comprising the fold-specific species set, all metabolites, and the covariates counted once.

Each model used an identical regularized random-forest specification [25]: 500 trees, maximum depth 10, minimum terminal-node size of five participants, balanced class weights computed from training-fold class frequencies, and a fixed random seed.

Performance was calculated from the 114 pooled out-of-fold predictions for each model. Prespecified metrics were the area under the receiver-operating-characteristic curve (AUC), precision, recall, specificity and F1 score. Precision was the proportion of participants predicted to have high blood pressure who were observed to have high blood pressure; recall the proportion of observed high-blood-pressure participants so classified; specificity the proportion of observed normal-blood-pressure participants so classified; and F1 the harmonic mean of precision and recall. AUC confidence intervals were estimated from 1,000 participant-level bootstrap resamples of the paired observed outcomes and pooled out-of-fold probabilities, with resamples containing a single outcome class discarded and redrawn; the 2.5th and 97.5th percentiles defined the two-sided 95% interval. These intervals describe uncertainty in each model’s AUC.

After cross-validated performance estimation was complete, each classifier was refitted once to the entire 114-participant sample solely for interpretation, applying the same preprocessing sequence using only this fitting sample. Random-forest Gini importance, reported as mean decrease in impurity, was used for ranking; these values were not used to estimate performance. Feature direction was annotated independently of importance by comparing untransformed mean feature values between high-blood-pressure and normal-blood-pressure participants, with missing metabolite values omitted from the corresponding group mean. A feature was labeled higher in high blood pressure when its mean was greater in the high-blood-pressure group and higher in normal blood pressure otherwise. The microbiome figure displays the 15 highest-ranked species and the combined figure the 20 highest-ranked omics features, in both cases excluding the four covariates from the displayed ranking.

Taxonomic variant letters, numeric identifiers and accession-like suffixes were removed from display labels while preserving genus and species where available, and metabolite class abbreviations were expanded to interpretable names.

The complete analytical workflow was implemented in an executable Python notebook using pandas, NumPy, SciPy and scikit-learn; publication figures were generated from notebook-produced result tables using ggplot2 in R and exported at 600 DPI. The notebook contains assertions for sole-source-file use, sample sizes, covariate restrictions, fold accounting, exclusions, random-forest parameters and figure existence.

## 3. Results

### 3.1. Study population and descriptive characteristics

150 participants contributed to the oral microbiome diversity and composition analyses (65 high blood pressure, 85 normal blood pressure). Application of the metabolite completeness criterion retained 114 participants for classification (56 high blood pressure, 58 normal blood pressure).

Median age was 16.0 years in both groups (p = 0.961). Participants with high blood pressure had a higher median BMI (25.2 [IQR 21.0–29.4] versus 22.6 [20.0–25.2] kg/m^2^; p = 0.021). Median neck circumference was also higher in the high-blood-pressure group (40.0 [37.0–42.0] versus 38.0 [36.0–40.0] cm; p = 0.037), as was median waist circumference, which did not reach statistical significance (85.0 [75.8–100.2] versus 80.5 [75.0–88.0] cm; p = 0.098). As expected for the outcome-defining measurements, SBP and DBP differed between groups (p = 4.8 × 10^−5^ and p = 1.7 × 10^−18^ respectively); neither was used as a predictor. The sex distribution did not differ significantly (p = 0.342). Type 1 diabetes was present in 85.7% of the high-blood-pressure group and 67.2% of the normal-blood-pressure group (p = 0.027), supporting its inclusion as a covariate in the primary classifiers. Dental and periodontal status was comparable between groups: median DMFT was 5.5 and 6.0 (p = 0.912), and periodontal disease was present in 23.2% of the high-blood-pressure group versus 14.3% of the normal-blood-pressure group (p = 0.333), indicating that the microbial differences reported below are unlikely to be explained by gross differences in caries experience or periodontal status. Excluding the outcome-defining SBP and DBP comparisons, none of the remaining nominal p values survived an approximate Bonferroni threshold of 0.005.

### 3.2. Oral microbiome diversity and community structure

Diversity analyses included all 150 participants rather than the 114 in the metabolomics-eligible classification sample. Shannon alpha diversity did not differ significantly between groups (Mann–Whitney U = 3207, p = 0.092; Figure 1). Bray–Curtis PCoA axis 1 explained 31.6% of the positive-eigenvalue variation and axis 2 explained 17.1%. In the unadjusted one-factor PERMANOVA, blood pressure group was associated with overall community composition, although the proportion of explained variation was small (pseudo-F = 5.549, R^2^ = 0.036, p = 0.001; 999 permutations; Figure 2). Together these results indicate a modest multivariate compositional difference without a detectable difference in within-participant diversity. Because the PERMANOVA was unadjusted, this association should not be interpreted as independent of participant characteristics that differed between groups.

**Figure 1.**
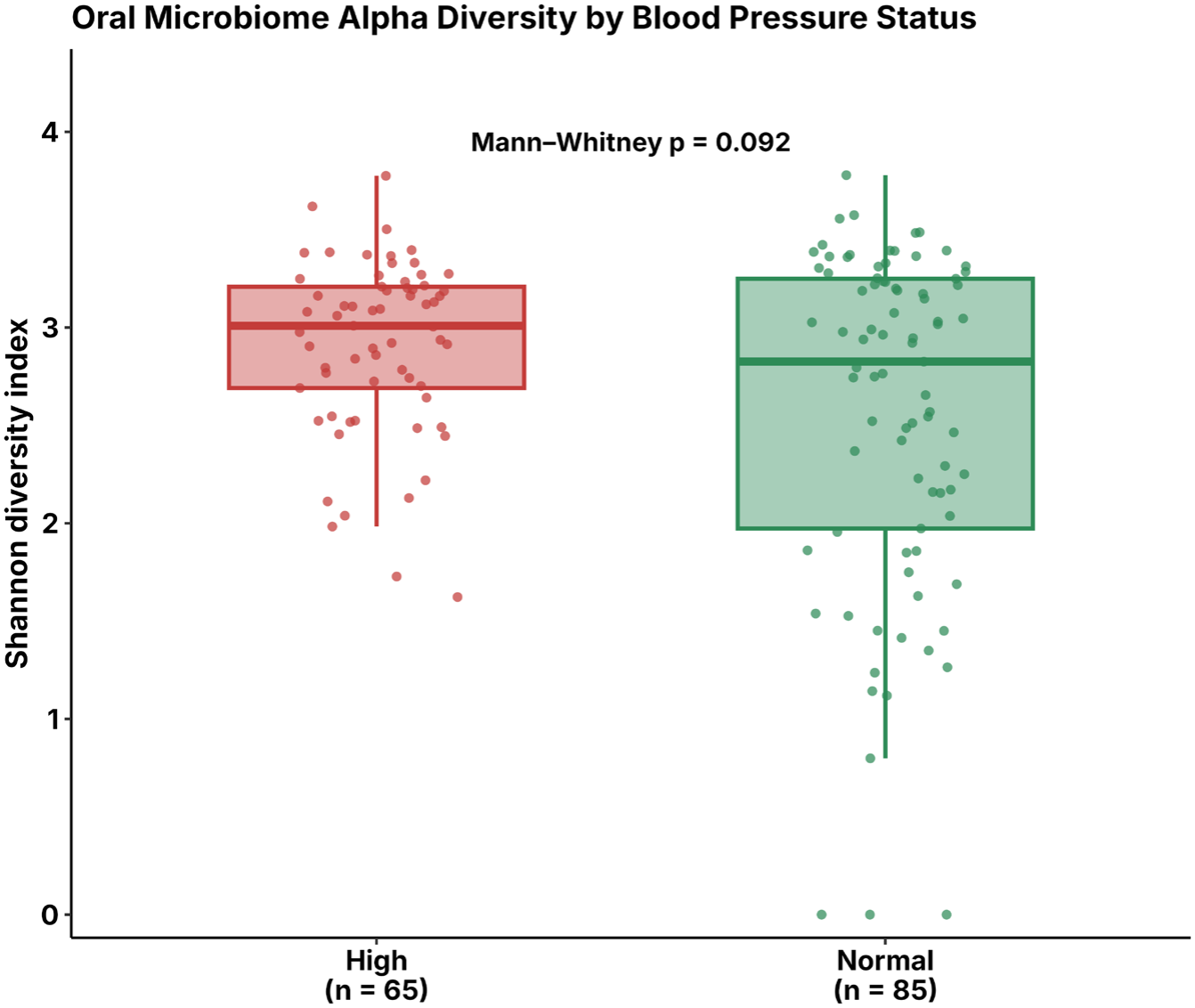
Oral microbiome alpha diversity by blood pressure status (N = 150). Shannon diversity; boxes show the interquartile range, centre lines medians, whiskers 1.5 × IQR, points individual participants. Annotation reports the two-sided Mann–Whitney U-test p value.

**Figure 2.**
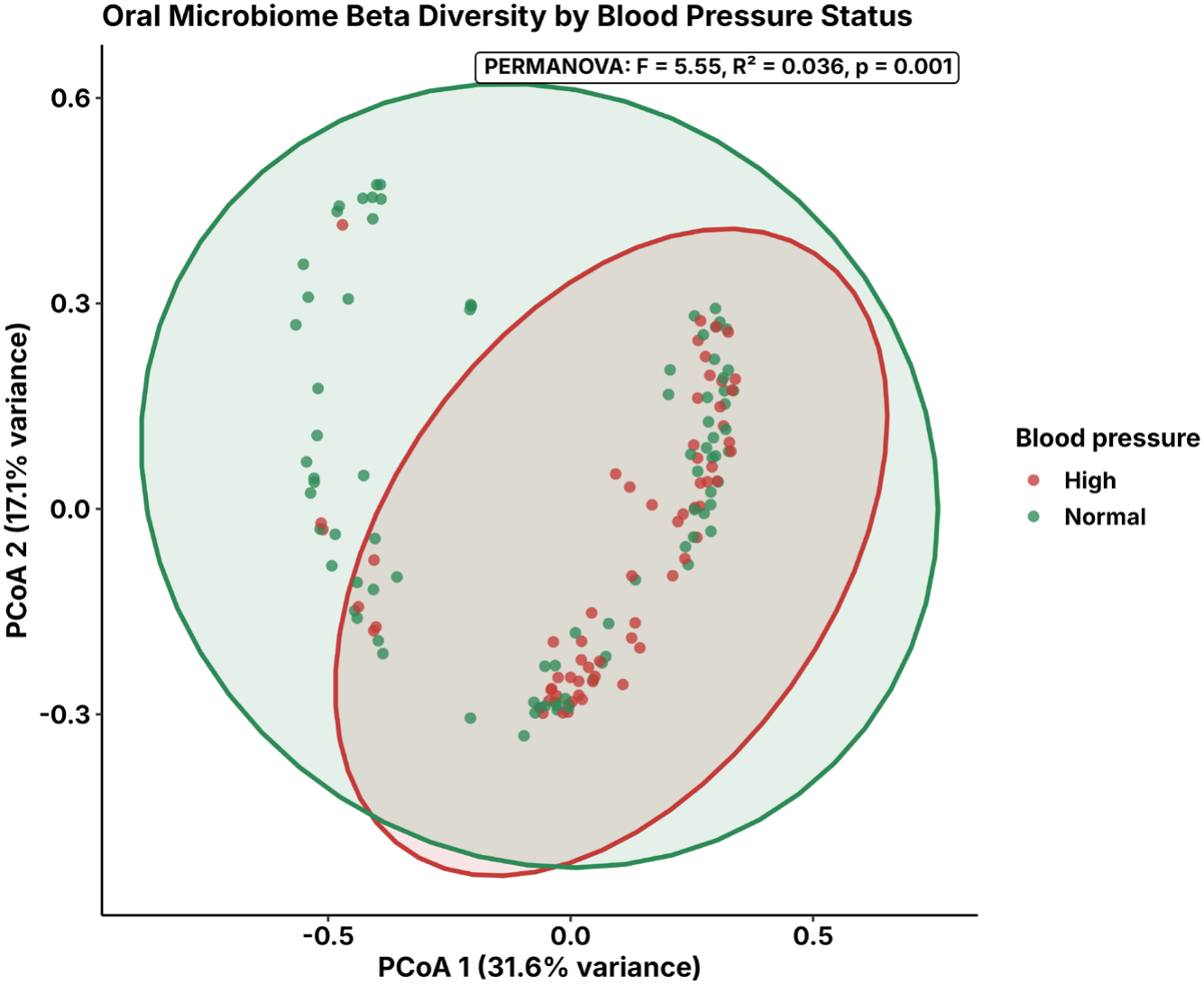
Oral microbiome beta diversity by blood pressure status (N = 150). Principal coordinates analysis of Bray–Curtis distances. Ellipses are group-specific normal-theory ellipses for visualisation only. Annotation reports an unadjusted one-factor PERMANOVA with 999 permutations.

### 3.3. Genus-level composition

The 15 genera with the highest mean relative abundance across the 150-participant sample were *Streptococcus, Prevotella, Veillonella, Neisseria, Porphyromonas, Gemella, Fusobacterium, Rothia, Leptotrichia, Nanosynbacter, Pauljensenia, Alloprevotella, Anaeroglobus, Lancefieldella* and *Oribacterium*; remaining genera were combined as Other. Participant-level stacked bars showed substantial within-group heterogeneity in both groups (Figure 3). This descriptive view was consistent with the modest PERMANOVA R^2^ and did not identify any single genus as determinative of blood pressure status.

**Figure 3.**
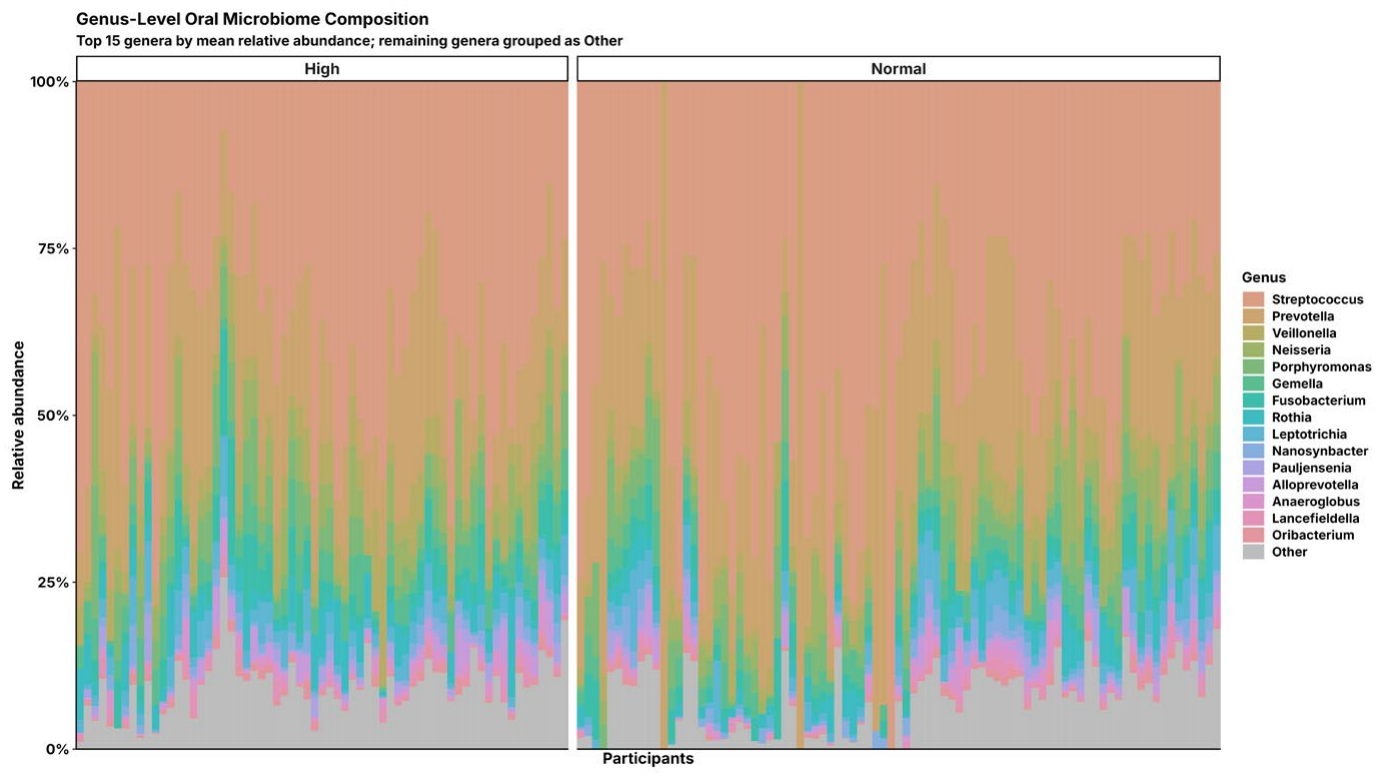
Genus-level oral microbiome composition (N = 150). Participant-level relative abundance for the 15 most abundant genera; remaining genera grouped as Other. Each bar sums to 100%.

### 3.4. Blood pressure classification

The primary non-invasive oral microbiome classifier achieved an AUC of 0.696 (95% CI 0.586–0.784), precision 0.621, recall 0.732, specificity 0.569 and F1 0.672. The blood-metabolite comparator achieved an AUC of 0.629 (0.522–0.729), precision 0.583, recall 0.500, specificity 0.655 and F1 0.538. The combined classifier achieved an AUC of 0.674 (0.564–0.768), precision 0.593, recall 0.571, specificity 0.621 and F1 0.582 (Table 2; Figure 4).

**Figure 4.**
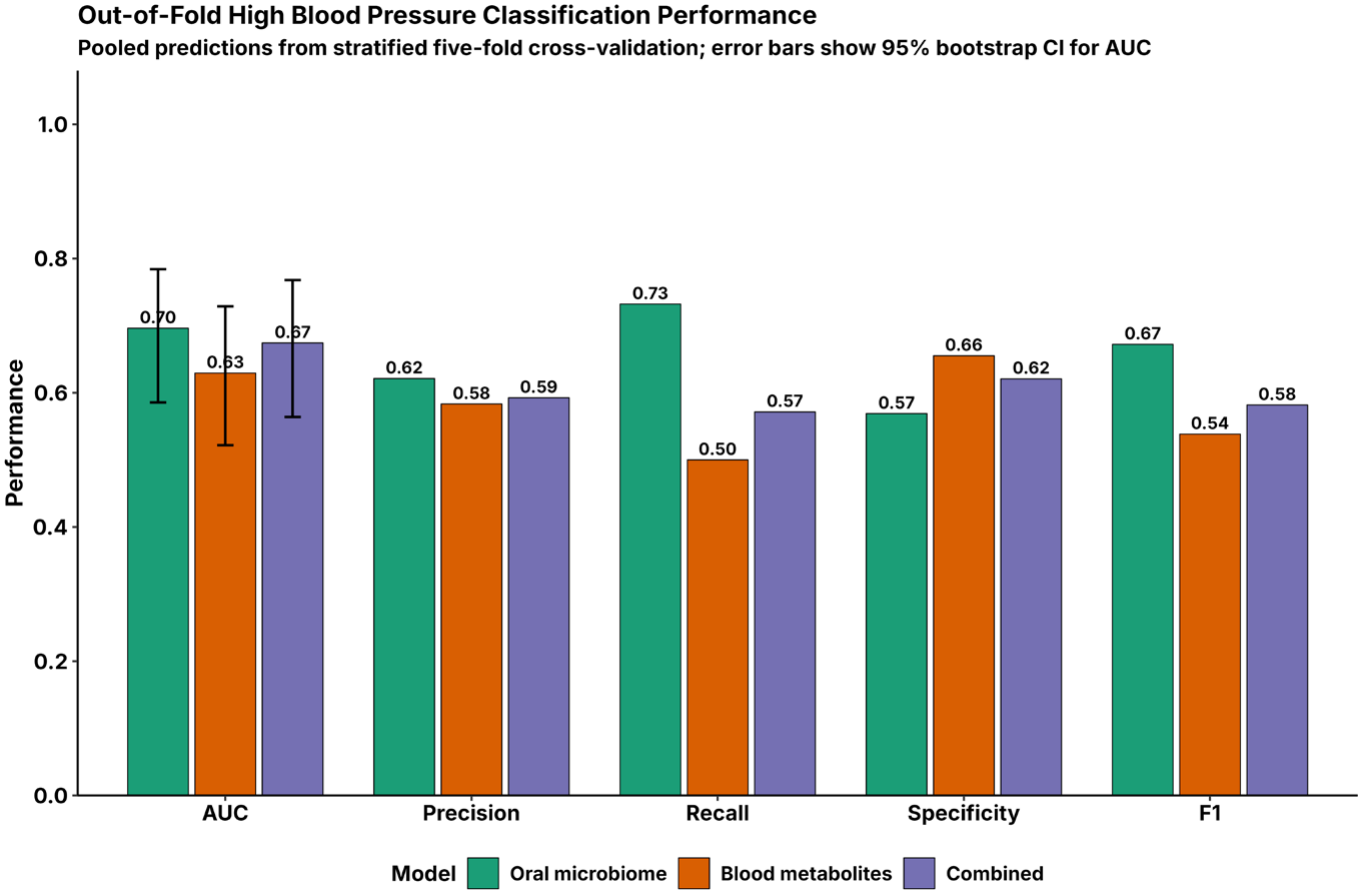
Blood pressure classification performance (N = 114). Metrics from pooled out-of-fold predictions under stratified five-fold cross-validation. Error bars shown for AUC only (95% bootstrap percentile intervals).

**Table 2.** Pooled out-of-fold blood pressure classification performance, primary analysis (N = 114).

| **Model** | **AUC [95% CI]** | **Precision** | **Recall** | **Specificity** | **F1** |
|---|---|---|---|---|---|
| Oral microbiome | 0.696 [0.586–0.784] | 0.621 | 0.732 | 0.569 | 0.672 |
| Blood metabolites | 0.629 [0.522–0.729] | 0.583 | 0.500 | 0.655 | 0.538 |
| Combined | 0.674 [0.564–0.768] | 0.593 | 0.571 | 0.621 | 0.582 |

Values were calculated from one pooled out-of-fold prediction per participant. AUC confidence intervals are percentile intervals from 1,000 participant-level bootstrap resamples. No formal paired tests comparing model AUCs were performed.

The oral microbiome classifier had the highest observed AUC, precision, recall, and F1 score among the three prespecified models, whereas the blood-metabolite comparator had the highest specificity. Adding blood metabolites to the oral microbiome did not increase the AUC relative to the microbiome-only model. Model-specific confidence intervals were wide and overlapped substantially, and because no formal paired tests of AUC differences were prespecified or performed, the differences between modalities should be interpreted descriptively rather than as evidence of superiority.

### 3.5. Microbiome feature importance

The leading microbial feature in the full-sample oral microbiome model was *Porphyromonas catoniae*. Other highly ranked features included *Lachnoanaerobaculum orale, Streptococcus parasanguinis, Streptococcus* sp., *Oribacterium asaccharolyticum, Pauljensenia* sp., *Catonella morbi* and *Streptococcus anginosus* (Figure 5). Among the top 15 microbial features, 14 were annotated as higher in normal blood pressure and one, *Streptococcus anginosus*, as higher in hypertension. Direction labels describe untransformed group means and do not imply monotonic effects or causal associations within the nonlinear random-forest model.

**Figure 5.**
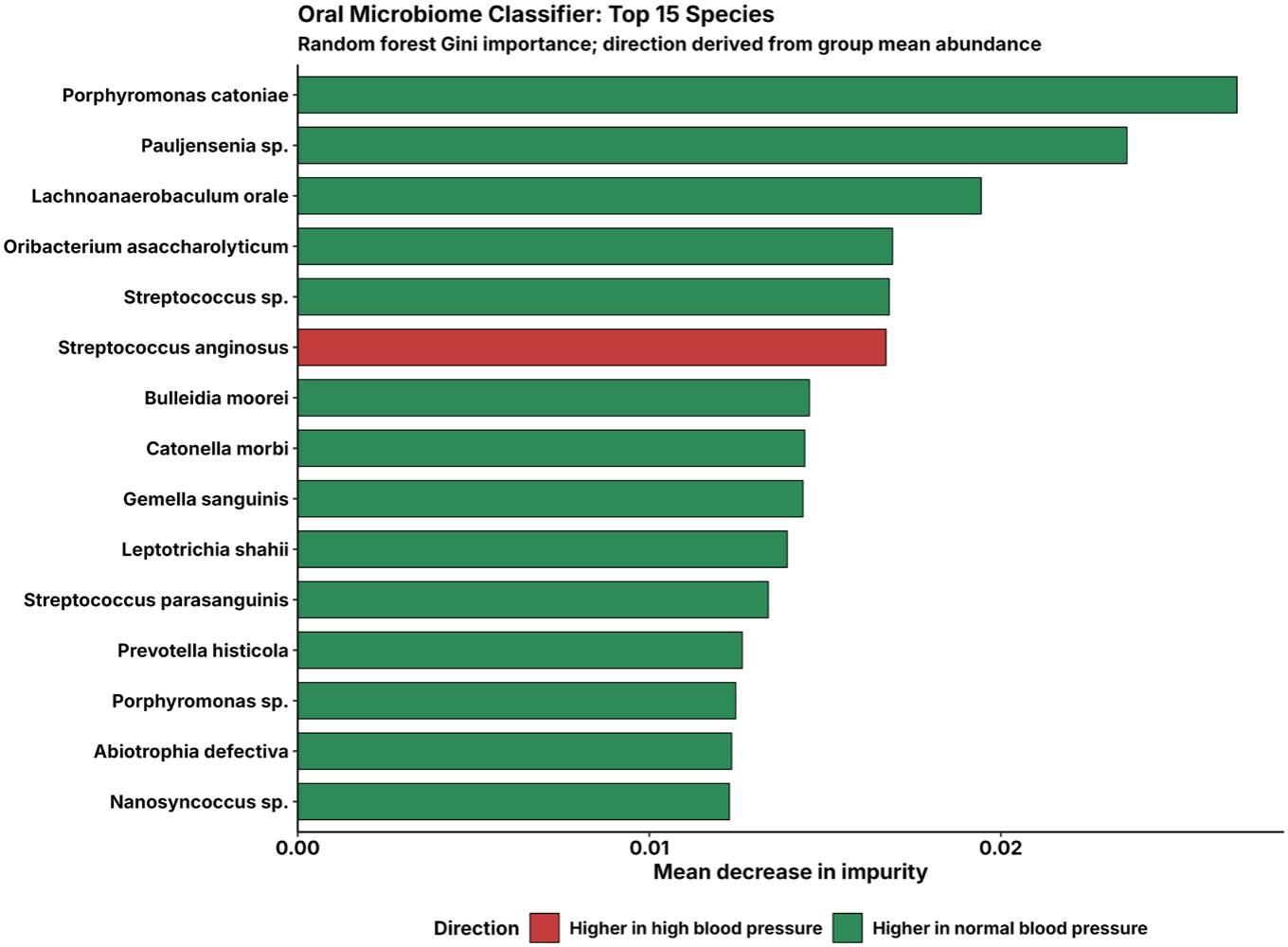
Microbiome feature importance. Top 15 species-level features from the full-sample oral microbiome random forest; bars show Gini importance. Red, higher mean abundance in high blood pressure; green, higher in normal blood pressure.

### 3.6. Combined-model feature importance

The four leading omics features in the combined model were phosphatidylcholine (42:4) (blood, higher in hypertension), lysophosphatidylcholine (20:0) (blood, higher in normal), *Porphyromonas catoniae* (microbiome, higher in normal) and phosphatidylcholine (40:9) (blood, higher in normal) (Figure 6). Among the top 20 combined-model features, 16 were blood metabolites and four were microbial species. This composition reflects full-sample Gini ranking under the regularized forest and should not be interpreted as a model-independent estimate of biological effect size or causal direction; in particular, the prominence of metabolites in this ranking coexists with the weaker out-of-fold discrimination of the metabolite-only model.

**Figure 6.**
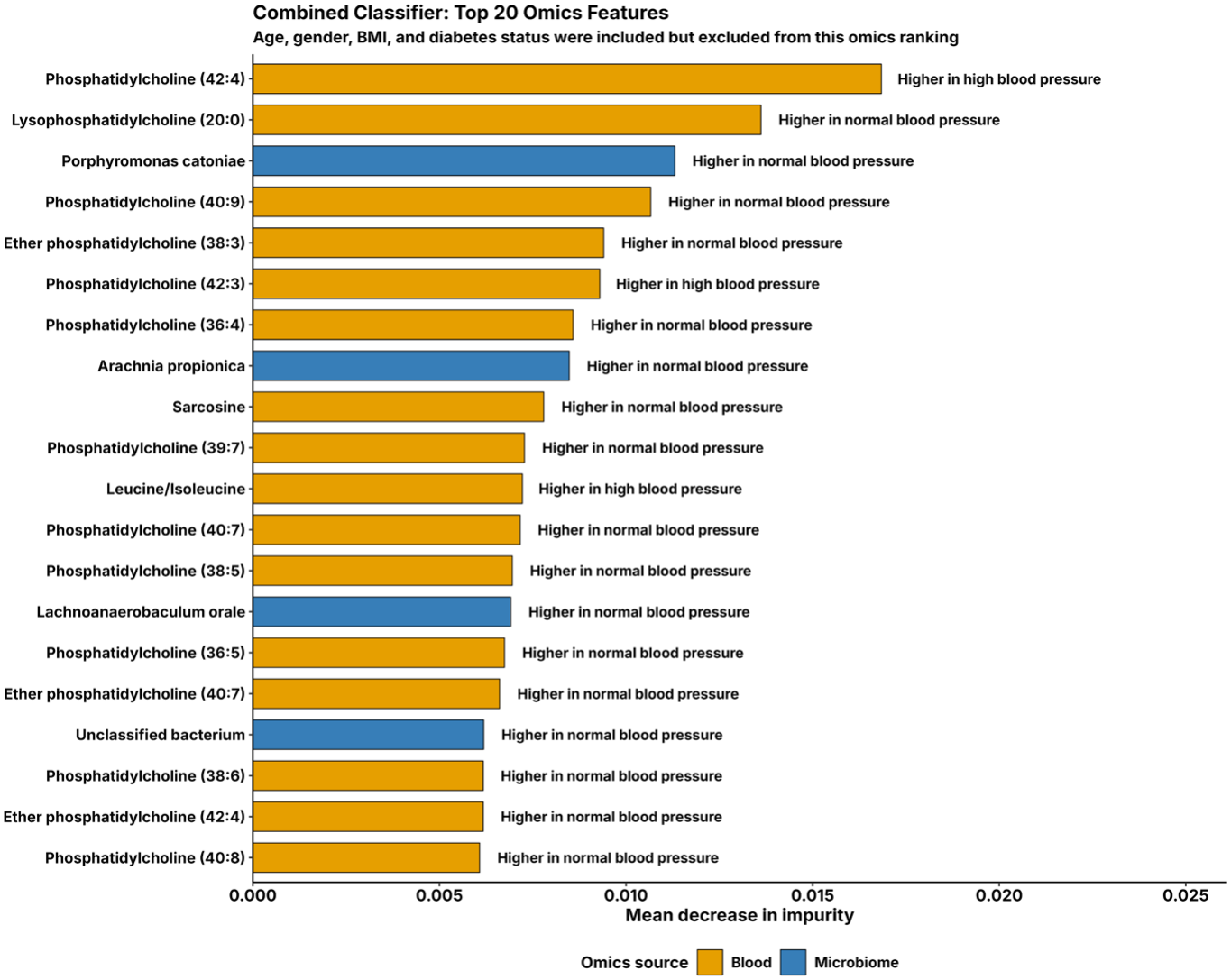
Combined-model feature importance. Top 20 omics features from the full-sample combined random forest, excluding covariates. Blue, microbiome; orange, blood metabolites. Labels give the direction of the untransformed group-mean difference.

## 4. Discussion

In this cross-sectional adolescent cohort, salivary microbial composition classified blood pressure status above chance (AUC 0.70). Its observed AUC was higher than that of a blood-metabolite comparator measured in the same participants (0.63), combining the two modalities did not improve the observed AUC (0.67). To our knowledge this is the first evaluation of the oral microbiome–blood pressure relationship in an adolescent population, extending a literature previously confined to adult and elderly cohorts [13,14,15].

Two mechanisms link the oral cavity to blood pressure regulation. First, a subset of oral commensal bacteria reduces dietary and salivary nitrate to nitrite, which is subsequently converted to nitric oxide, a potent vasodilator central to endothelial homeostasis [6,7] It was suggested that disrupting these nitrate-reducing bacteria with antiseptic mouthwash measurably raises blood pressure in healthy adults [8], lower abundance of nitrate-reducing taxa has been associated with adverse cardiometabolic profiles [9], and hypertensive adults show lower salivary nitric oxide alongside depletion of health-associated commensals [10]. Second, periodontal inflammation is associated with hypertension in meta-analysis [11], and non-surgical periodontal therapy lowers blood pressure in patients with periodontitis, supporting a causal contribution rather than shared confounding alone [12].

The highest-ranked feature, Porphyromonas catoniae, was more abundant in participants with normal blood pressure. P. catoniae has been described as a core species linked to dental and periodontal health and is associated with shallow rather than deep periodontal sites [27]. Its lower abundance in the elevated-blood-pressure group is therefore consistent with loss of a health-associated community member rather than with pathogen enrichment. A similar reading applies to Streptococcus parasanguinis, Pauljensenia sp. (formerly within Actinomyces) and Catonella morbi, all early or health-compatible colonizers of the oral biofilm that ranked highly and were more abundant in normotensive participants [28].

The single top-ranked feature with a higher mean abundance in the elevated-blood-pressure group, Streptococcus anginosus, is notable because it is the one taxon here with direct prior cardiovascular support [ref]. In the postmenopausal cohort of LaMonte and colleagues, S. anginosus was among the species associated with a higher risk of incident hypertension [14], and in the SCAPIS cohort it showed the strongest association of any species with subclinical coronary atherosclerosis and with circulating inflammatory markers [29].

Several non-exclusive mechanisms could produce the pattern observed. First, depletion of nitrate-reducing oral commensals could reduce nitric oxide bioavailability and raise vascular tone, a pathway supported experimentally in adults [8] and reflected in lower salivary nitric oxide among hypertensive adults [10]. Second, a shift toward an inflammation-associated oral community could contribute systemically, consistent with the meta-analytic association between periodontitis and hypertension and with the blood pressure reduction observed after periodontal therapy [11,12]. Third, the relationship may be bidirectional or reversed: elevated blood pressure and its physiological correlates, including altered salivary flow and sympathetic tone, could themselves reshape the oral environment. Fourth, shared upstream drivers, particularly dietary sodium and nitrate intake, and adiposity, could shape both the oral community and blood pressure without either causing the other, a possibility given weight by the recent demonstration that dietary pattern modifies oral microbiome–hypertension associations [16] and by the higher BMI, neck and waist circumference observed in our high-blood-pressure group.

The higher observed AUC for the non-invasive salivary modality than for circulating metabolites was not an anticipated result and warrants careful interpretation. The metabolite features that ranked highest in the combined model are biologically reasonable candidates, diacylglycerols and related lipid species have been associated with blood pressure and incident hypertension in adults [30], and lysophosphatidylcholines have established pro- and anti-inflammatory vascular activity [31]. A plausible substantive reading is that in a cohort of 16-year-olds, blood pressure elevation has not yet produced the circulating metabolic derangement seen in adults, while the oral ecosystem, directly exposed to diet, hygiene and local inflammation, already differs. This should be tested rather than assumed.

### Limitations

Several limitations qualify these findings. The classification sample of 114 participants was modest relative to the number of candidate predictors, and performance was evaluated within a single five-fold split without external validation; repeated cross-validation or nested resampling would give a more stable estimate. The bootstrap intervals were calculated from pooled out-of-fold predictions and therefore do not capture uncertainty arising from repeated model fitting and fold assignment.

Feature-importance rankings were derived from full-sample impurity importance and should be considered exploratory, since correlated predictors and sampling variation affect both their magnitude and their ordering [32]. Blood pressure was measured at a single visit, whereas a clinical diagnosis of hypertension requires elevated readings on three separate occasions [3]; some participants classified as having high blood pressure would therefore not meet diagnostic criteria on repeat measurement. Finally, the design supports association and classification rather than causality, and residual confounding by oral hygiene, diet, recent infection or antibiotic exposure, all of which influence both microbial composition and blood pressure, cannot be excluded.

### 4.2. Future directions

External validation in larger, multi-center adolescent cohorts with community-representative recruitment and harmonized sampling and sequencing protocols is the immediate priority, together with formal model comparison, calibration assessment and evaluation of clinically relevant operating thresholds. Longitudinal analyses would establish whether oral microbial patterns precede the development of elevated blood pressure, track with blood pressure or weight change, or respond to periodontal treatment. Integrating microbial profiles with salivary nitric oxide, systemic inflammatory markers and quantified dietary sodium and nitrate intake would allow the candidate mechanisms above to be separated rather than enumerated.

## 5. Conclusions

Oral microbial composition classified adolescents with and without hypertension at a level above chance, suggesting that oral microbiome profiles may serve as potential biomarkers of blood pressure status. Saliva offers a convenient, minimally invasive, and relatively low-cost sample for microbiome research and testing, making it particularly suitable for adolescent populations. These findings support further investigation of the oral microbiome as a complementary tool for assessing hypertension risk. Future studies should validate these results in larger, independent populations and identify the microbial taxa and functional pathways associated with elevated blood pressure. A better understanding of these associations may reveal potential targets for intervention and inform the development of strategies to prevent or manage hypertension in adolescents.

## Author Contributions

list author initials and specific contributions (conceptualization, methodology, software, validation, formal analysis, investigation, resources, data curation, writing—original draft, writing—review and editing, visualization, supervision, project administration, funding acquisition). All authors have read and agreed to the published version of the manuscript.]

## Institutional Review Board Statement

The study was conducted in accordance with the Declaration of Helsinki and approved by the Institutional Review Boards of the Kuwait Ministry of Health, Tufts University and the Dasman Diabetes Institute.

## Informed Consent Statement

Written informed consent or assent was obtained from all participants and/or their legal guardians prior to participation, including consent for publication of anonymized data.

## Data Availability Statement

The datasets presented in this article are not readily available because of participant privacy and institutional data-governance restrictions. Requests to access de-identified data should be directed to the corresponding author.

## Acknowledgments

The authors thank all participants and their families, as well as the research team who supported recruitment, specimen collection and clinical examinations.

## Use of AI Tools

The authors used a generative artificial intelligence tool to support language editing and reference-format checking. All outputs were reviewed, verified and revised by the authors, who remain fully responsible for the final content of this manuscript.

